# Diverse colony architectures and morphologies among *Legionella* species on conventional growth media

**DOI:** 10.64898/2026.12.14.773783

**Authors:** Frederik Hammes, Marianne Grimard-Conea, Jürg Sigrist

**Affiliations:** Eawag, Swiss Federal Institute of Aquatic Science and Technology, Überlandstrasse 133, CH-8600 Dübendorf, Switzerland

**Keywords:** *Legionella* spp., iridescence, filamentous growth, colonies, BCYE agar, GVPC agar

## Abstract

Cultivation is used worldwide for the detection, isolation and quantification of *Legionella* spp. and standardised in international norms. Nonetheless, different *Legionella* species grow dissimilarly on standard media, and accurate first-tier identification relies largely on the experience of the analyst. Here we documented and compared the growth of 24 *Legionella* isolates representing 15 species on conventional Buffered Charcoal Yeast Extract (BCYE) agar and Glycine–Vancomycin–Polymyxin B– Cycloheximide (GVPC) agar under standard cultivation conditions (37 °C, 3–8 days). Different *Legionella* isolates showed diverse (and often atypical) morphologies when cultivated under the same conditions. We further found that cultivation on GVPC agar frequently resulted in colonies diverging substantially in size, colour and morphology from colonies grown on BCYE agar. Such morphological heterogeneity may result in under-reporting of *Legionella* concentrations or even failure to identify relevant *Legionella* species in clinical and environmental samples. Finally, we used confocal laser scanning microscopy to associate distinct colony architectures such as concentric zonation, reticulate patterns and iridescence to specific filamentous cellular arrangements and pleomorphism. These results highlight (1) the remarkable diversity amongst *Legionella* spp., (2) the influence of selective cultivation media on colony phenotype, and (3) the importance of standardised analyst training. The digital image repository generated in this project can serve as a valuable starting reference resource for researchers and analysts for the recognition and identification of *Legionella* species.

**Importance:** This study highlights the variability between *Legionella* species and serogroups. On a practical level, it informs researchers and practitioners on the challenges in correct *Legionella* colony identification, providing a first stepping stone for training early career analysts in *Legionella* detection. Fundamentally this variability further emphasizes the need to consider diverse species-specific behaviours when studying environmental responses of *Legionella*.

## 1. Introduction

The genus *Legionella* currently comprises 76 known species (c.a. 65 validated) of which approximately half have been associated with a clinical outcome, most notably Legionnaires’ disease and Pontiac fever (Cristino et al., 2026; Hammes et al., 2025). Cultivation on agar is used worldwide for the detection, isolation and quantification of *Legionella* spp., and the methodology is defined and standardised in international norms such as ISO 11731:2017 (Grandbastien et al., 2025). Two agar compositions are conventionally recommended, namely Buffered Charcoal Yeast Extract (BCYE) agar supplemented with L-cysteine, and the same agar additionally supplemented with selective antibiotics referred to as Glycine–Vancomycin–Polymyxin B–Cycloheximide (GVPC) agar, both used under standard cultivation conditions (37 °C, 3–9 days) (Grandbastien et al., 2025; Scaturro et al., 2020). However, neither of these growth media are exclusive for *Legionella* spp. growth, and correct first-tier identification and enumeration rely heavily on the experience of the analyst.

Oft-cited descriptions of *Legionella* colony morphology characterise colonies as convex with entire margins (i.e. smooth, even edges), a white centre with a textured appearance described as “speckled”, “mottled” or “cut-glass”, bordered by blue, purple, green, or red iridescence (Mietzner and Stout, 2002; Brooks et al., 2004; Fields, 2007; Kozak et al., 2012; Edelstein and Lück, 2015). Some features become less distinct in older colonies, which enlarge, become more opaque, may lose their iridescence, and may become umbonate (i.e. with a raised bump in the center) and develop uneven spreading edges (Edelstein and Lück, 2015). Challenging is that the descriptive language is often imprecise (e.g., cut-glass or ground glass), usually not supported by representative photographic evidence, and consistently generalised for all *Legionella*, disregarding species-level differences. With respect to the latter, it is known (and logically inferred) that different *Legionella* species will grow dissimilar under the same cultivation conditions. A study by Lee et al. (1993) described differences in the ability and extent of growth of 28 *Legionella* species, noting that standard agar favours *L. pneumophila*. Wang et al. (2016) described two *L. feeleii* isolates with colony morphology atypical of the general *Legionella* colony descriptions (above), and further noted different morphologies for two isolates of the same species. In similar vein, Koide et al. (2008) described atypical *L. pneumophila* sg2 colonies with papillated colony morphology (i.e. small, rounded projections). Finally, one interesting study showed considerable variability in microcolony morphology between species during growth in epithelial-like Vero cell cultures, although the authors observed no relatable differences between the colonies when grown on BCYE agar (Ogawa et al., 2001). Despite all of these observations, there exist to our knowledge no study to date systematically documenting the morphological variability between *Legionella* species on agar under the same incubation conditions, or exploring the underlying reasons for some of the unique colony features that are observed and used as general colony descriptors.

In this study we examined the growth of 24 *Legionella* spp. isolates on conventional BCYE and GVPC agar, comparing colony morphology, size and colour, with the purpose of (1) highlighting the variability between species/serogroups, and (2) initiating the development of basic visual guidance that can support the training of analysts for first-tier identification of *Legionella* spp. on agar plates.

## 2. Materials and Methods

### 2.1. *Legionella* isolates

A total of 24 *Legionella* isolates were used in this study. This included 18 clinically-associated isolates, namely *L. londiniensis, L. anisa, L. feeleii, L. bozemanii, L. jordanis, L. longbeachae, L. pneumophila* SG1(a), *L. pneumophila* sg1(b), *L. pneumophila* sg6 *and L. pneumophila* sg8 (obtained from the National Legionella Reference Centre, Bellinzona, Switzerland) and *L. micdadei* (DSM16640*), L. rubrilucens* (DSM11884), *L. gormanii* (DSM16641), *L. maceachernii* (DSM16642), *L. dumoffii* (DSM17625*), L. erythra* (DSM17644*), L. wadsworthii* (DSM21896), and *L. taurinensis* (DSM21897) (obtained from the Deutsche Sammlung von Mikroorganismen und Zellkulturen collection (DSMZ, Germany)). Additional environmental isolates included two *L. pneumophila* sg1 (env) strains, an *L. pneumophila* sg3 (env) and an *L. rubrilucens* (env) strain, all isolated from tap water, as well as two *L. pneumophila* sg4 (env) strains and one *L. pneumophila* sg5 (env) strain isolated from a cooling tower. The environmental strains were identified by the Swiss National Legionella Reference Centre with MALDI-TOF MS, with additional serotyping of *L. pneumophila sg*2-15 strains using antisera of the Dresden panel (produced by the Technical University of Dresden). For clarity, the annotation “(env)” denotes the environmental isolates, while “(a/b)” denotes different isolates of the same serogroup. The isolates were selected to represent a broad diversity of *Legionella* species and serogroups, including species of known clinical relevance, rather than to reflect their relative abundance in environmental or clinical samples.

### 2.2. Cultivation conditions: different isolates

Cryo-cultures were streaked on BCYE agar and grown for 3 – 5 days (37 °C). The pre-grown isolates were transferred to fresh BCYE (Thermo Fisher Scientific) and GVPC (BioRad) agar plates. In short, bacteria from a single colony were picked up by softly touching the colony perimeter with a sterile pipette tip and then transferred to the new agar plates by softly spotting the agar surface. Each isolate was spotted in triplicate, with three isolates per plate, resulting in nine equally spaced colonies per agar plate. The plates were incubated in a humidity incubator at 37 °C for eight days and analysed on day 3, 6 and 8. To assess the impact of growth media suppliers, a sub-set of five species were subsequently compared on BCYE (Thermo Fisher Scientific), GVPC (Thermo Fisher Scientific) and GVPC (BioRad) agar plates (37 °C, six days).

### 2.3. Cultivation of an atypical *L. pneumophila* sg1 strain

One of the *L. pneumophila* sg1 isolates displayed atypical colony morphology and was further investigated by inoculating nine replicates on a BCYE agar plate (as above). After seven days of incubation (37 °C), two distinct types of papillate outgrowth was identified, sampled and each was replated nine-fold on BCYE agar (as above). Colony morphology was observed for all after four and six days of incubation, and the outgrowth isolates were tested with conventional Polymerase Chain Reaction (PCR) to refute the possibility of contamination or co-culture in the colonies (Methods S1, Supplementary information).

### 2.4. Image capture and processing

Colonies were photographed using an Olympus OM-D E-M1 Mark III camera fitted with a M.Zuiko Digital ED 60mm F2.8 Macrolens with the following settings: aperture (f-number) = f10; shutter speed = 1/250; ISO = 200; RAW acquisition. Colonies were illuminated with an Olympus STF-8 Twin Flash positioned approximately 30° above the agar surface. The camera was positioned exactly perpendicular to the agar plate with a working distance of approximately 10 cm. Colony size was calculated from a scaled ruler imaged at the same magnification. Apart from size, colony morphology was described based on the colony mrgins, zonation, structural colour (iridescence) and presence of reticulate patterns (Figure 1; Table S1).

**FIGURE 1:**
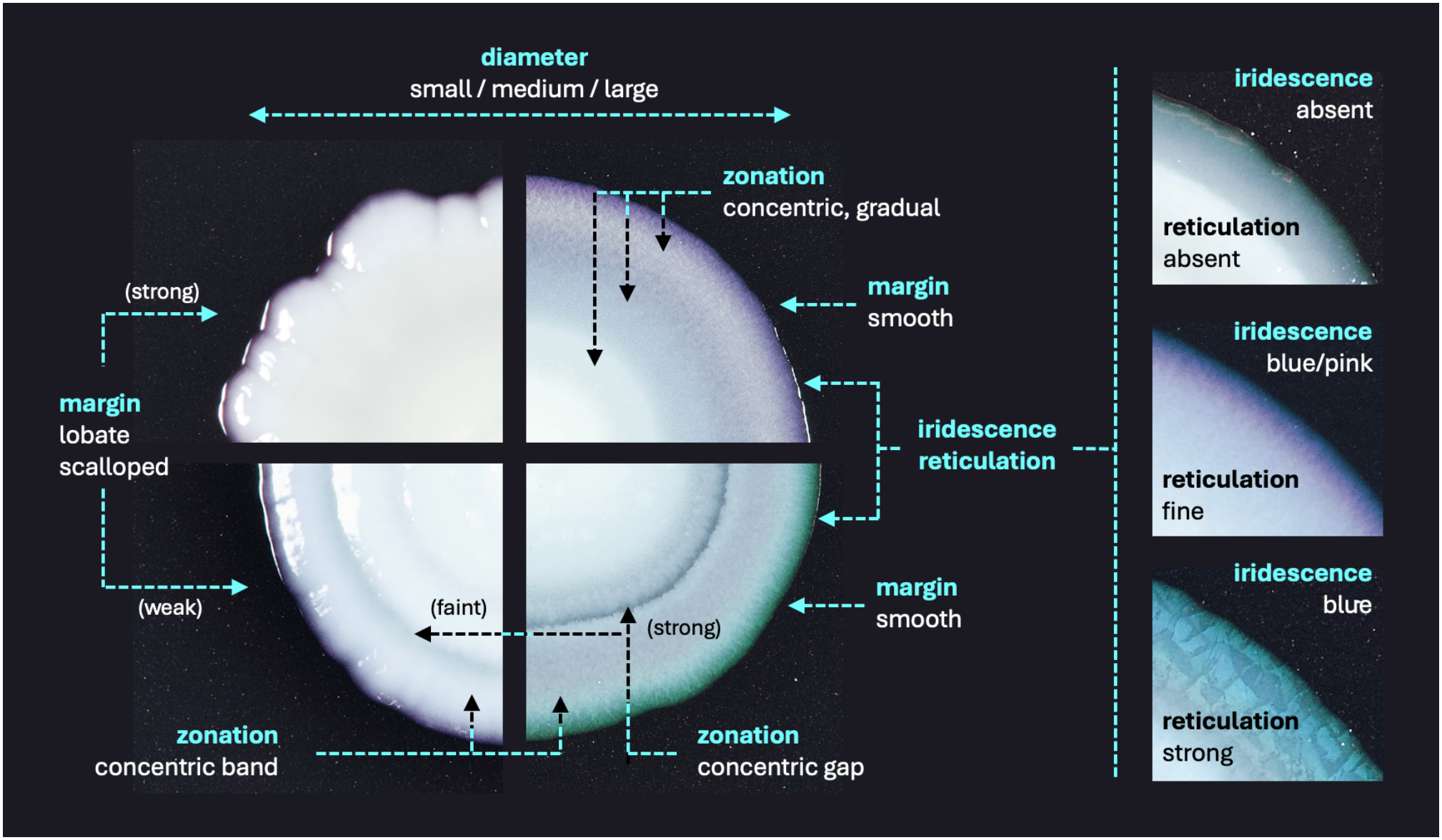
Visual guide to the nomenclature used in this study through examples from actual *Legionella* spp. colonies. For illustrative purposes, this figure contains duplicated sub-sections of colonies shown in Figures 2B, 2C, 2G, 2K, 2L, and 2W, scaled dissimilarly.

### 2.5. Confocal laser scanning microscopy

For confocal laser scanning microscopy (CLSM), the *Legionella* colonies were first fixed with formaldehyde vapor fixation. In short, a filter disc was placed in the lid of the petri-dish and wetted with 0.5 mL formaldehyde. The petri dish was then closed with parafilm in incubated overnight to allow fixation. Fixed colonies were dissected from the agar and stained with SYBR Gold (100x diluted) by adding 10 µL per colony and incubating at room temperature for > 15 min. Colonies were observed and imaged using Leica TCS SP5 II CLSM (Leica Microsystems, Wetzlar, Germany) with objectives ranging from 2.5 – 20x, using 488 nm laser excitation and standard filters for emission.

### 2.6 Data availability

Raw images were converted to jpeg format and shared in an image repository without further processing (https://doi.org/10.6084/m9.figshare.33136097; https://doi.org/10.6084/m9.figshare.33137147; https://doi.org/10.6084/m9.figshare.33137156; https://doi.org/10.6084/m9.figshare.33137159; https://doi.org/10.6084/m9.figshare.33137162; https://doi.org/10.6084/m9.figshare.33137165).

## 3. Results

### 3.1. Variability in colony morphologies

#### General variability

We recorded substantial within-species and between-species variation in *Legionella* colony morphology, including marked differences in colony size (e.g., *L. dumoffii* vs. *L. feeleii*), margin eveness (e.g., *L. pneumophila* sg1a vs. *L. pneumophila* sg3(env)), concentric zonation (e.g., *L. wadsworthii* vs. *L. londiniensis*), cncentric gaps (e.g., *L. longbeachae*) and iridescence (e.g., *L. longbeachae* vs. *L. rubrilucens*) (Figure 2, Figure 3). The data was consistent across triplicate colonies (for all additional images and data, see supplementary files (Table S1) and the online image repository).

**FIGURE 2:**
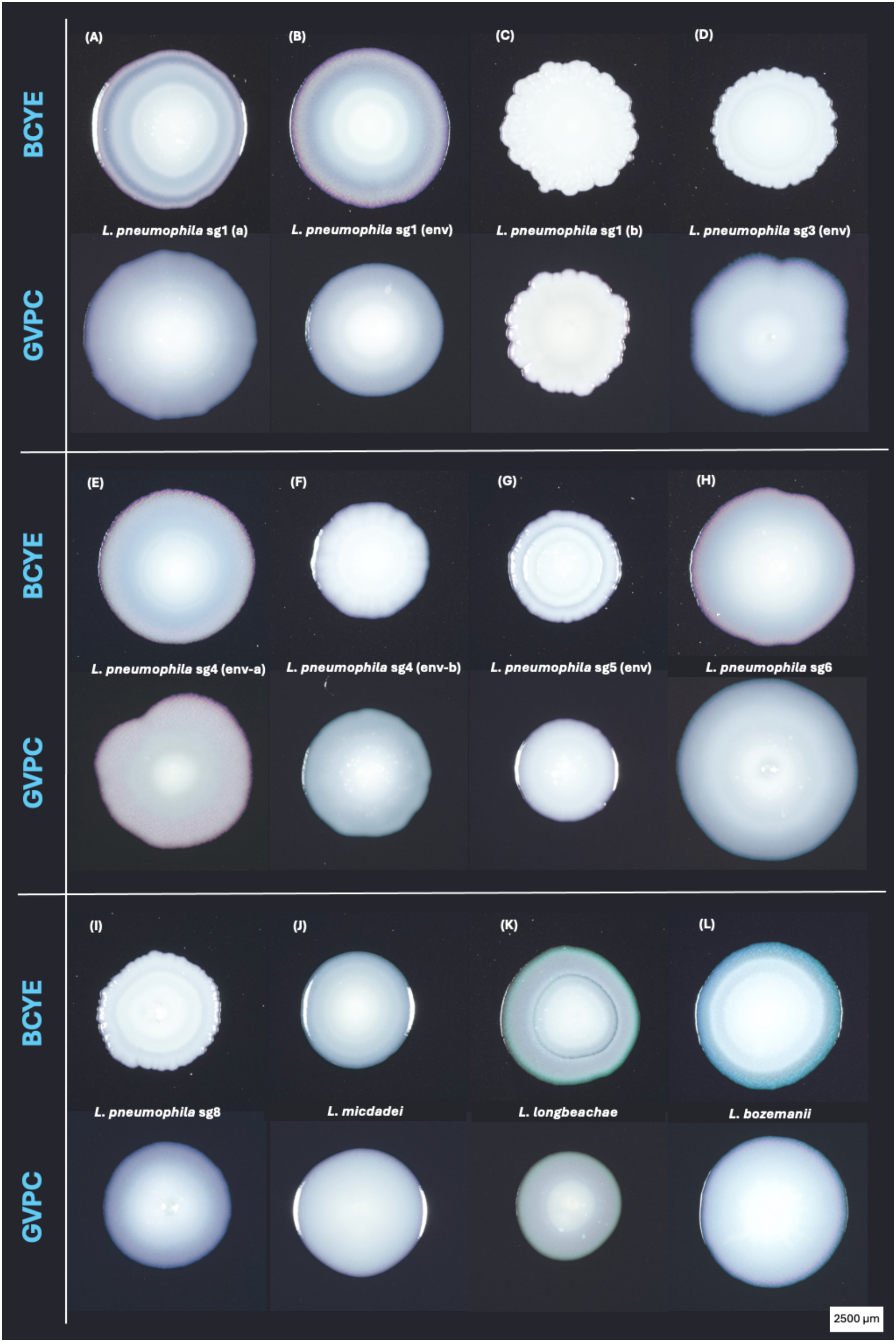
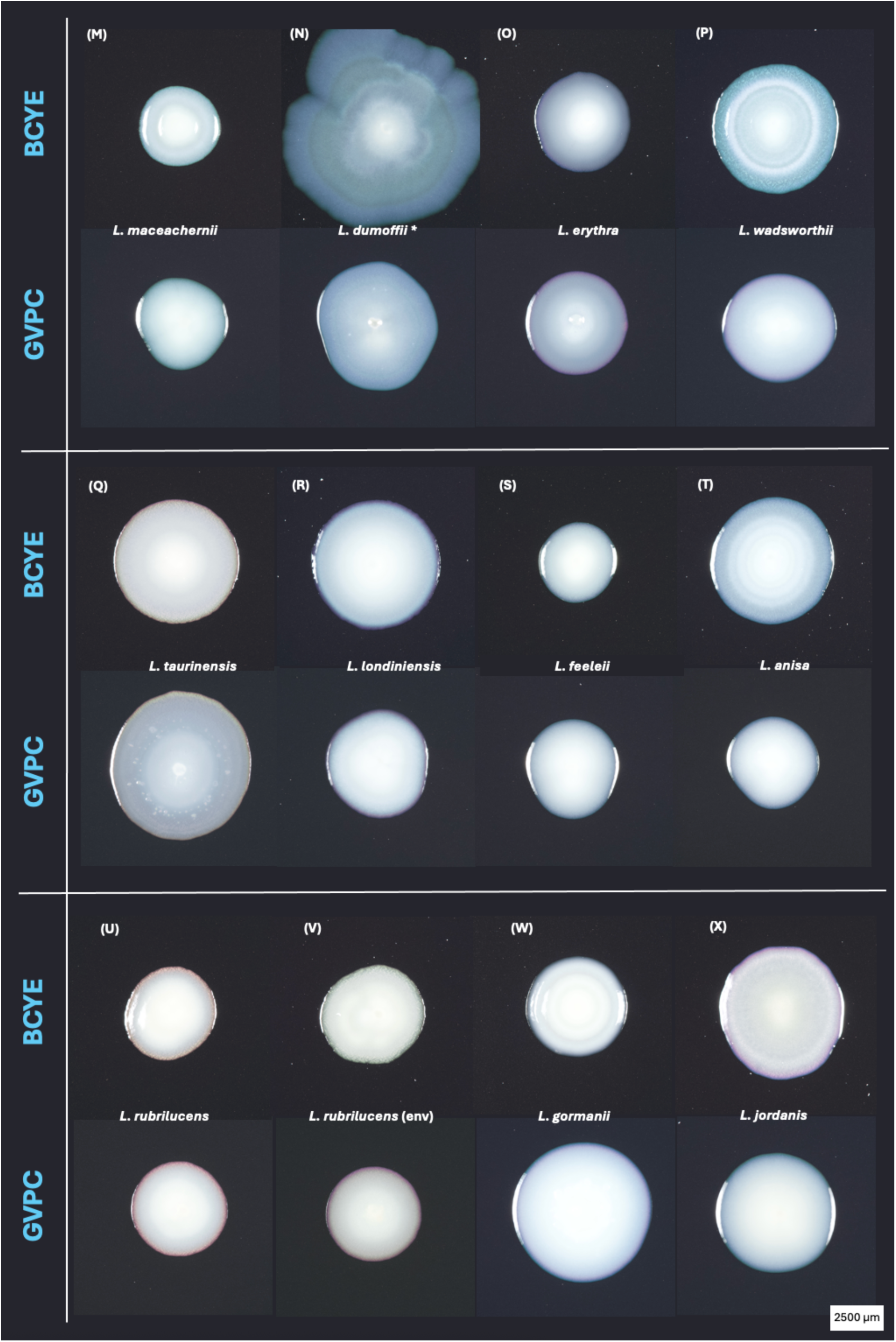
Variable *Legionella* colony morphologies for 24 species/serogroups grown on BCYE and GVPC agar (37 °C, 6 days). The scale bar (2500 μm) applies to all images. Original images are available from the online repository. Subsections of selected colonies are duplicated in Figure 1 and Figure 4 respectively, as indicated in the figure descriptions.

**FIGURE 3:**
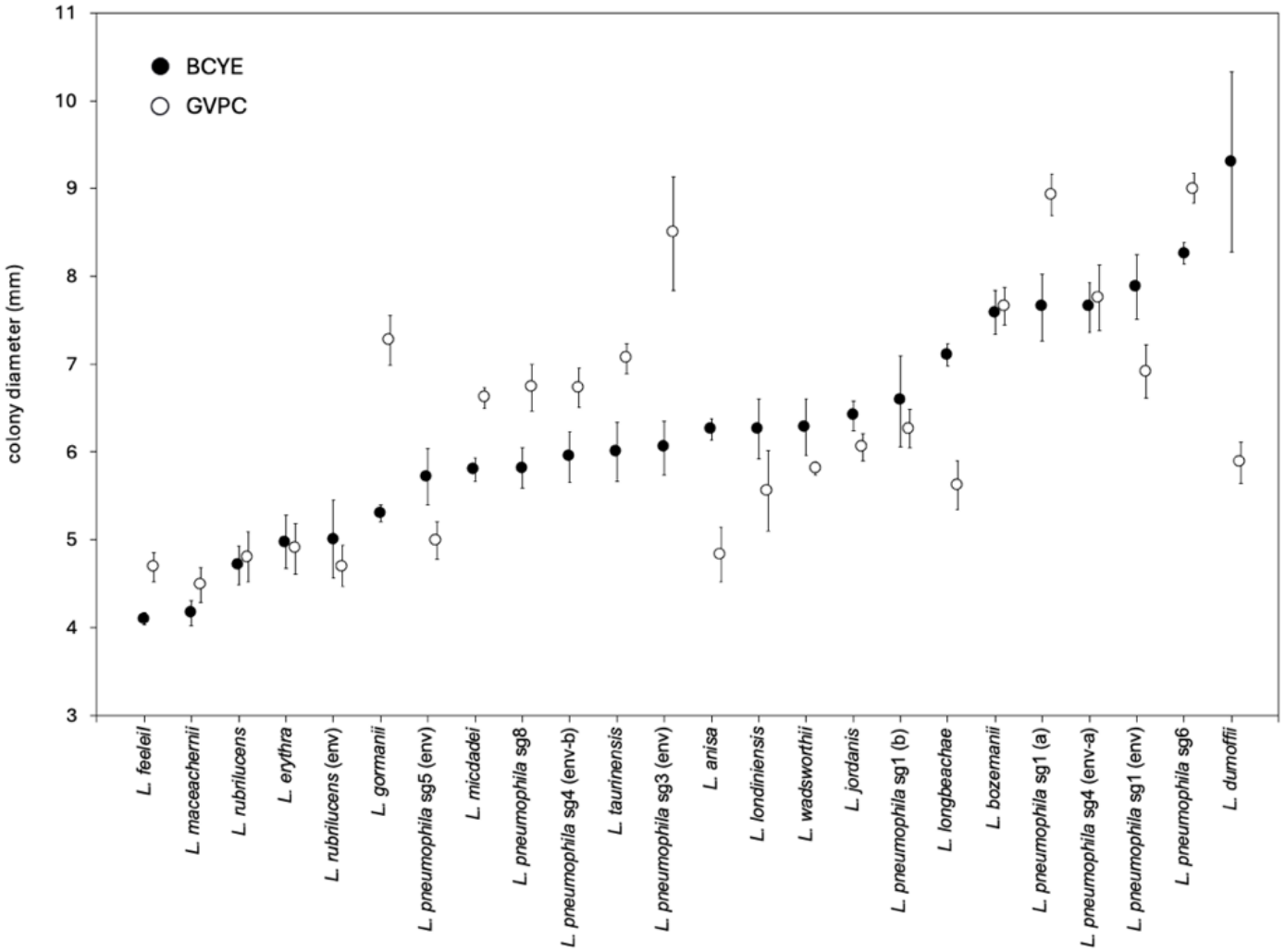
Colony size of *Legionella* isolates grown on BCYE and GVPC agar (37 °C, 6 days). Data shows the mean and standard deviation (n = 3), arranged from smallest to largest for the BCYE data.

#### Differences between BCYE and GVPC agar

For several, but not all, isolates, colony morphology differed substantially when grown on GVPC agar compared with BCYE agar (Figure 2, Figure 3). The most notable differences included loss of prominent concentric zonation (e.g., *L. pneumophila* sg1(env)), colony size substantially decreasing (e.g., *L. dumoffii*) or increasing (e.g., *L. gormanii*), and altered or diminished iridescence (e.g., *L. wadsworthii*).

#### Atypical colony morphologies

We observed atypical colony morphologies for at least 10 of the 24 species/serogroups on BCYE agar, deviating considerably from standard descriptions in the literature. Notable examples include *L. pneumophila* sg1(b), *L. pneumophila* sg3(env), *L. pneumophila* sg4(env-b), *L. pneumophila* sg5(env), and *L. pneumophila* sg8, all of which formed colonies with distinct lobate margins (i.e. edges with pronounced waves or rounded lobes) not typically associated with *Legionella* species (Figure 2). In addition*, L. maceachernii*, *L. erythra*, and *L. feeleii* produced particularly small colonies (Figure 2, Figure 3) with little or no detectable iridescence, which may be difficult for inexperienced analysts to recognize as *Legionella* spp..

#### Iridescence

Figure 4 highlights the diversity of structural patterns and structural colours (i.e., iridescence) between isolates, which were typically most pronounced at the colony periphery. In general, stronger iridescence was associated with more prominent reticulate patterns/textures (see below). Iridescent colours were reproducible between isolates grown on the same medium but changed over time, generally being more pronounced in younger colonies than in older colonies (data not shown).

**FIGURE 4:**
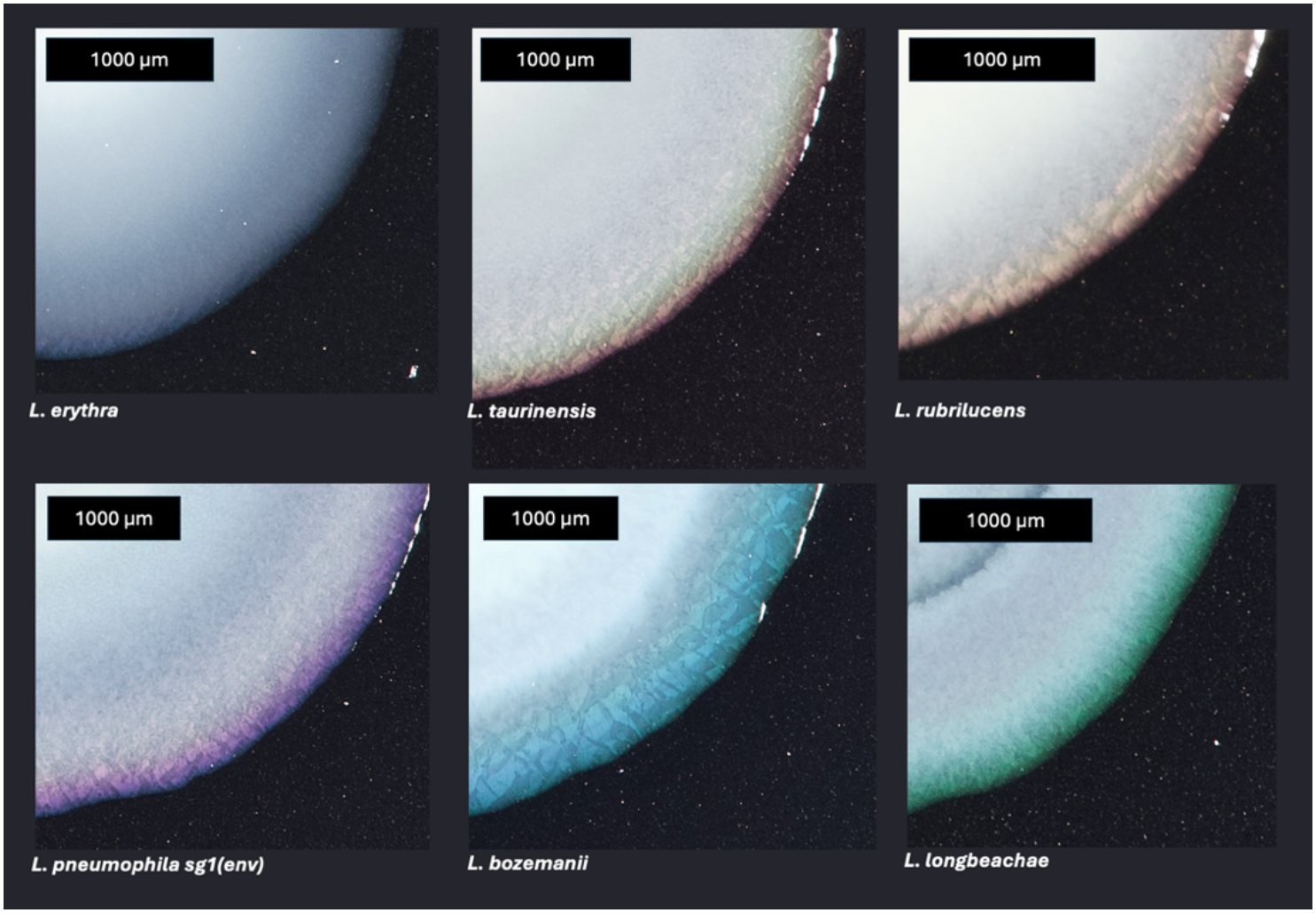
Example of different iridescent colours detected in *Legionella* isolates growing on BCYE agar (37 °C, 6 days). *L erythra* was added as a “control” strain not showing clear iridescence. For illustrative purposes, this figure contains duplicated sub-sections of colonies shown in Figures 2B, 2K, 2L, 2O, 2Q, and 2U, magnified dissimilarly. The scale bars (1000 μm) apply to individual images.

### 3.2 Variable *L. pneumophila* sg1 colony outgrowth

One of the *L. pneumophila* sg1 isolates developed atypical colonies with lobate/scalloped margins (Figure 2C). These relatively thick and dense white colonies developed peculiar papillate outgrowth, appearing around day 5 to day 8 (Figure 5). The result was reproducible; all replicates had some degree of outgrowth (Figure S1). We observed mainly two different morphologies in the outgrowth, namely thin white opaque growth (Figure 5A1) and thin iridescent growth (Figure 5B1). When these outgrowth sub-colonies were sampled and re-inoculated, they did not revert to the original atypical morphology. Instead, they developed thin flat colonies with more conventional *Legionella* morphology including clear reticulate patterns, nonetheless clearly differing from each other in both size and iridescent colours (Figure 5, Figure S1). These observations seem to mirror previous descriptions by Koide et al. (2008) of atypical *L. pneumophila* sg2 colonies with outgrowth from the colony margins. We could not distinguish between genetic or phenotypic variation in these sub-types. However, both were confirmed with PCR to be *L. pneumophila* sg1, thus excluding contamination by another bacterial species or serogroup as the explanation for the observation.

**FIGURE 5:**
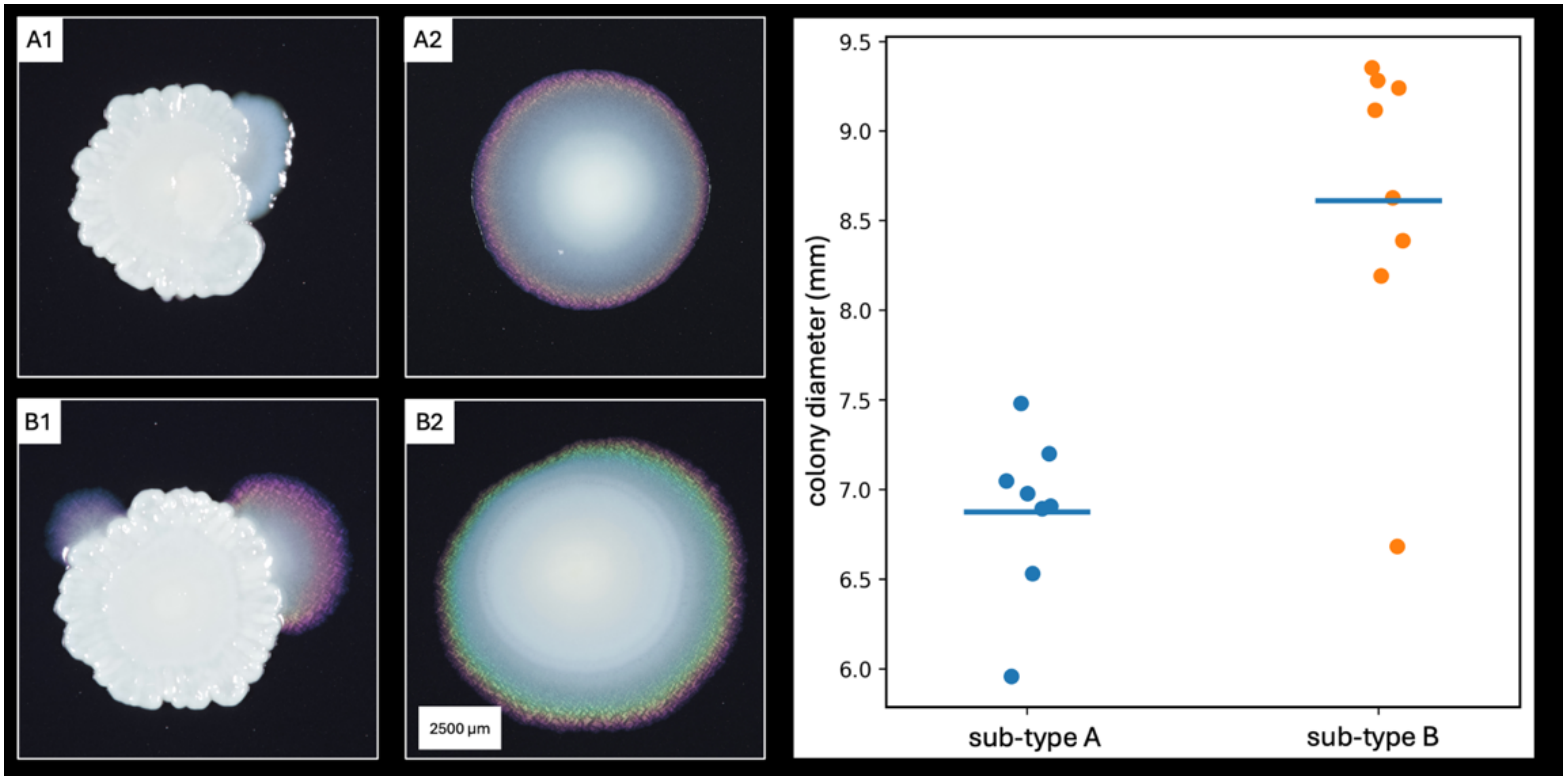
Papillate outgrowth in atypical *L. pneumophila* sg1(b) colonies revealing two morphological sub-types (A1, B1) that developed unique morphologies during subsequent sub-culturing (A2, B2), including different colony size (C). The scale bar (B2) applies to all images. Duplicates of each colony image are shown in the supplementary information (Figure S1A3, S1A8, S1B4 and S1C4), and a duplicate of Figure 5B2 is shown in Figure 7.

### 3.3 Confocal microscopy reveals colony sub-structures

Several *Legionella* species formed distinctive colony sub-structures (Figure 2), including a variety of reticulate patterns and distinct concentric zonation. Microscopic analysis revealed that these structures appeared to arise from coordinated changes in cellular morphology and spatial organisation within the colonies, and likely contributed to the observed iridescence (Figure 6, Figure 7). As an example, *L. longbeachae* consistently formed a particularly sharp concentric gap and further concentric zonation when grown on BCYE agar (Figure 2K, Figure 6A, Figure 6B). Closer examination revealed long filamentous cells and clear differentiation in the cellular organization in the region of the concentric gaps. Although the cells remained filamentous throughout, densely packed inner regions transitioned into an intermediate zone characterised by collective filament alignment, where the filaments organised into coherent, undulating bundles with swirling architecture, before reverting to a more densely packed arrangement (Figure 6C). Towards the outer concentric zonation, we observed transition in cellular morphology from organized filamentous cells to short rod-shaped single cells (Figure 6D).

**FIGURE 6:**
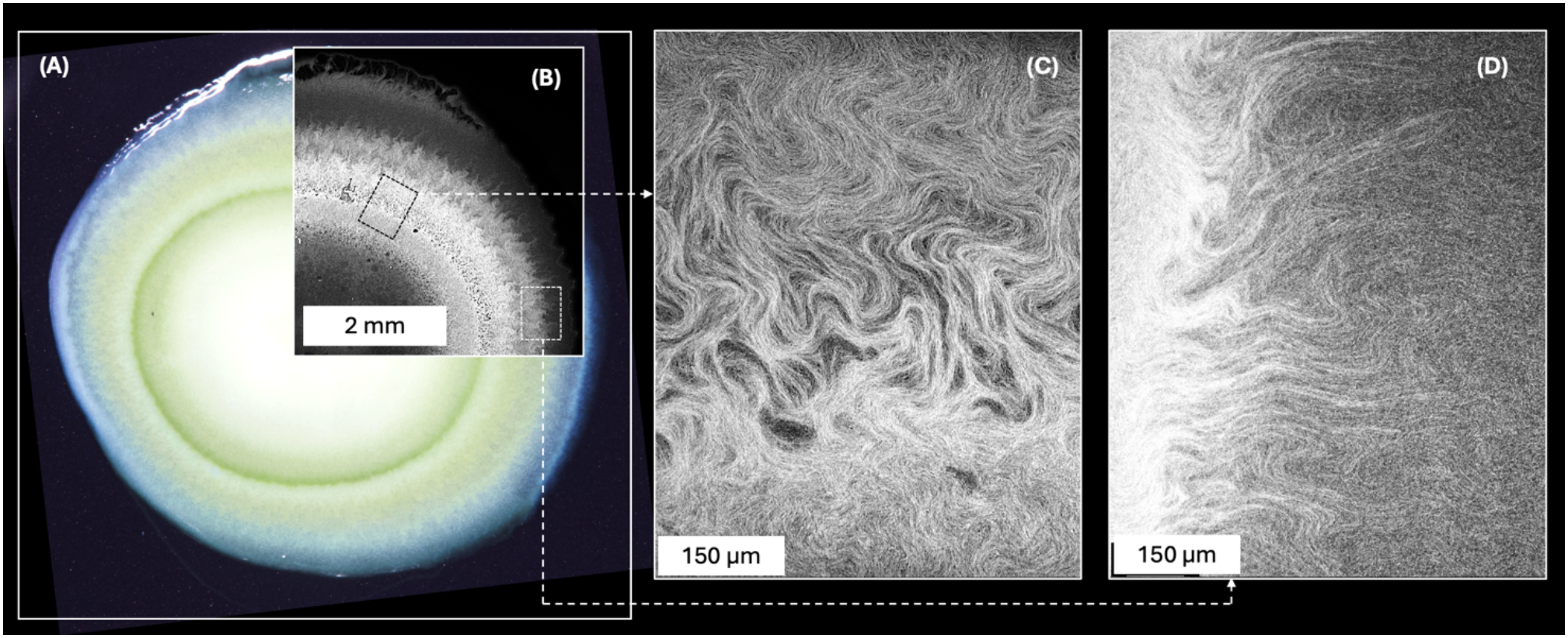
Concentric zonation in *L. longbeachae* (BCYE agar, 37 °C, 7 days) caused by filamentous cell organization and pleomorphism. (A) Macro-lens photography of the entire colony. (B) Confocal laser scanning microscopy inlay of a colony subsection, showing two concentric zonation areas of interest depicted at higher magnification in (C) and (D). Different scale bars apply to the images in which they are shown.

**FIGURE 7:**
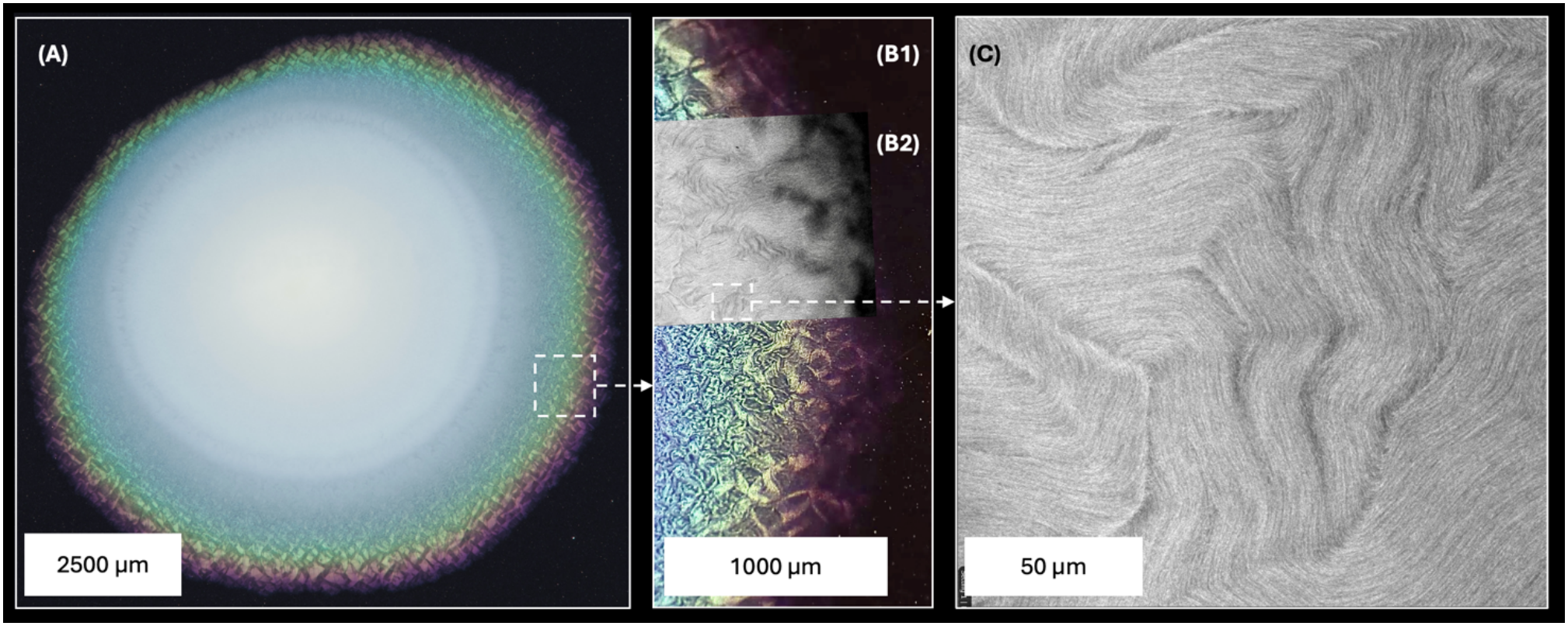
Reticulate patterns and iridescence seen in *L. pneumophila* sg1 (BCYE agar, 37 °C, 6 days) caused by filamentous cell substructures. (A) Macro lens digital photography of the entire colony. (B1) Stereomicroscopy image of the colony edge, with a confocal laser scanning microscopy inlay (B2) of a subsection, and an area of interest at higher magnification (C). Different scale bars apply to the images in which they are shown. Figure 7A is a duplicate of Figure 5B2 and Figure S1B4. Figure 7B1 is a magnified subsection of Figure 7A, that was digitally sharpened to highlight the reticulate pattern.

We further found that the reticulate patterns, which were closely associated with iridescence (Figure 4), likely describe a subset of related morphological phenomena resulting from tight cellular packing of predominantly filamentous cells. As an example, Figure 7 shows a colony of *L. pneumophila* sg1 (outgrowth colony from Figure 5), imaged with macro-lens photography (Figure 7A) and through a stereo microscope with oblique (i.e. angled) lighting (Figure 7B1), clearly showing the patterns and the related iridescence. Confocal microscopy revealed uneven cellular substructures (Figure 7B2), which, when viewed at higher magnification, shows filamentous cells packed tightly together with distinct sharp bends and curves (Figure 7C; Figure S2). The consequence of the latter is a mosaic of panes or panels positioned at slightly different angles, responsible for variable light reflection, observed patterns, and iridescence.

## 4. Discussion

### 4.1. Variability in colony morphology

*Legionella* is a large and diverse genus comprising more than 70 known species and at least 60 more presumptive species (Gabrielli et al., 2024), so the variability in colony morphology on synthetic media seen in Figure 2 is to be expected. While previous literature pointed towards such variability (Lee et al., 1993; Kozak et al., 2012), a comprehensive comparison of different species, particularly those of known clinical relevance, has to our knowledge not been done. The goal of this work was to highlight the morphological variability between colonies from different species/serogroups on standard growth media. We showed predominantly data from day six of incubation. However, it is known that incubation time affects colony morphology, and some guidelines suggest that it is prudent (albeit not always practical) to analyse colonies microscopically already from day three onwards (Edelstein and Lück, 2015). Hence, raw image data from all other sampling days are available in the online image repository.

Multiple biological and environmental factors affect colony morphology and size (Porter et al., 2025). With respect to size, Lee et al. (1993) generally noted larger colony sizes for *L. pneumophila* compared to non-*pneumophila* species, and particularly small colony sizes for *L. feeleii*, the latter of which supports our observations (Figure 2S). It is furthermore evident that, in the presence of competing flora (e.g., as in environmental samples), the colony sizes will be considerably smaller than described here, where there was a maximum of only nine colonies per plate (Chacón et al., 2018). Concentric zonation, including thin translucent gaps or broad bands, was observed in the colonies of several species and can be the result of several well-known biological processes. For example, Chu et al. (2025) demonstrated that concentric gap-like zonation in an *E. coli* colony is a deterministic process driven by the interplay between microenvironmental nutrient depletion and a growth-dependent genetic switch. Yamazaki et al. (2005) attributed concentric gap structures in *Bacillus subtilis* and *Proteus mirabilis* to density dependent periodic switching between motile and non-motile cellular states. We did not investigate the mechanistic drivers of concentric zonation in *Legionella* in further detail, as it was most likely resulting from different mechanisms for different *Legionella* species, and, while interesting, not the primary aim of this study. However, we did find that thin filamentous growth is apparently particularly common in *Legionella* colonies and appear to be one of the underlying drivers of distinct colony morphologies such as concentric gaps and bands as well as the reticulate patterns when observed with oblique lighting (discussed further below). While *Legionella* bacteria are usually described as rod-shaped, pleomorphism is well known for these bacteria. For example, Edelstein and Lück (2015) specifically refers to *Legionella* recovered from colonies on agar as “long filamentous bacillus 10 to 25 μm in length”. Furthermore, several studies described a large number of different morphologies including thin filaments as part of the growth cycle of *L. pneumophila* (Faulkner and Garduno, 2002; Robertson et al., 2014), and for different *Legionella* species/serogroups growing in different environments (Katz et al., 1983). An example of such pleomorphic transition is shown in Figure 6D, where filamentous *L. longbeachae* cells revert to short rod-shaped cells in one of the concentric zones.

It is recognized that unique morphological features such as concentric gaps, concentric bands, patterns and iridescence may be influenced by the biological and environmental factors mentioned above, as well as by sampling processing steps (e.g., acid/heat pre-treatment), colony age and size, the lighting source and the method of observation (e.g., naked eye vs microscopy). Hence, the images shown in this study serve to highlight differences between species/strains, but should not necessarily be taken as the exact morphologies observed when analysing complex water samples.

### 4.2. Practical relevance

Despite known limitations, cultivation on semi-solid media remains the gold standard for microbiological investigations of *Legionella* (Sylvestre et al., 2025; Scatturo et al., 2020) and isolation of novel species (Cristino et al., 2023). Importantly, the comparison of BCYE and GVPC agar showed that colony appearance was not only species-dependent, but also medium-dependent, with many isolates displaying clear changes in size, zonation, margins, or iridescence between media. Differences in media composition from different suppliers (as in our experiments) can account for variability in growth (Ditomasso et al., 2020). However, a subset of samples grown on BCYE and GVPC agar from the same supplier further supported our findings, showing that both the isolate and the growth media composition contribute to the observed morphological differences (Supplementary Figure S3). This has practical relevance because GVPC is often used as the first cultivation step for complex environmental matrices (e.g., wastewater, cooling tower), whereas BCYE (with/without cysteine) is subsequently used for confirmation. Unfortunately, the diverse colony morphology shown here can result in false-negative first-tier identification of putative *Legionella* colonies on agar, leading to the underestimation of *Legionella* concentrations, or failure to identify and isolate all *Legionella* species during both routine monitoring, outbreak investigations and research studies. In this regard, an important observation was that multiple atypical colonies (i.e. deviating from standard descriptions (Edelstein and Lück, 2015)) belonged to species/serogroups of known clinical relevance, e.g., *L. pneumophila* (Figure 2C) and *L. feeleii* (Figure 2S). Hence, a first-tier mischaracterisation can be particularly consequential from a health perspective. This challenge can be alleviated on four levels, namely: (1) It emphasizes the need to limit subjective first-tier screening by broadly assessing all colony types growing on agar with rapid methods such as PCR (Eble et al., 2021), MALDI-TOF (Pascale et al., 2020) or latex agglutination (Reyrolle et al., 2004), although this is not always practically feasible; (2) It calls for further implementation of molecular tools during outbreak/case investigations to supplement and inform potentially bias cultivation based methods; (3) It opens an opportunity to develop additional growth media favouring non-*pneumophila* species (Gabrielli et al., 2024), particularly those not yet cultivated or known to grow poorly on conventional media; (4) Finally, it creates an opportunity for increased international efforts to share data and knowledge. The latter can in theory easily be achieved through joint online repositories where routine laboratories can upload example images as presented in this study, which can subsequently be used as a basis for training and supporting new analysts and researchers, and potentially for developing machine learning tools towards automated identification.

### 4.3. Micro-structures, patterns and colours

We observed in many *Legionella* colonies reticulate patterns, usually clearest on the periphery or in younger colonies. Although there is a lack of comparative images available in the literature, we believe that these patterns present the “cut-glass” or “speckled” appearance frequently reported for *Legionella* colonies (Kozak et al., 2012; Edelstein and Lück, 2015). Confocal imaging revealed these patterns to be substructures in the colony architecture arising from sharp bending of tightly packed thin filaments (e.g., Figure 7). This is, to our knowledge, the first specific descriptions of these substructures in *Legionella* species on cellular level, with substantial opportunities for further investigations. Structural colour (iridescence) was spatially associated with these substructures (e.g., Figure 4, Figure 7) and is a typical feature of many *Legionella* colonies (Kozak et al., 2012; Edelstein and Lück, 2015). Importantly, these colours are not pigments but result from light scattering due to structural organization in the colony (Figure 4, Figure 7), and the phenomenon has been described for other bacteria previously. For example, Kientz et al. (2016) demonstrated that self-organised cellular micro-structures form hexagonal photonic crystals in the strongly iridescent marine bacteria *Cellulophaga lytica*, directly linking colony substructures to iridescence. Similarly, Johansen et al. (2018) showed rod-shaped cells of a *Flavobacterium* isolate arranging in dense hexagonal substructures with photonic properties. Finally, Kee (2025) described iridescence in *Tenacibaculum discolor*, noting the development of mutants with different iridescent colours within a colony. The latter seemingly relates to our observations in Figure 5, where *L. pneumophila* sg1 sub-types showed clear iridescence when the original parent colony did not. In this study we link iridescence to the reticulate patterns in the colonies, and associate these patterns and colours primarily with tightly packed filamentous cells that twist and bend to form three-dimensional micro-structures. As interesting as this phenomenon is on a fundamental level, it only marginally contributes to *Legionella* colony identification and is therefore probably of limited practical value.

## 5. Conclusions

- Considerable variation in colony morphology highlights the phenotypic diversity among the *Legionella* isolates
- Colony appearance differed markedly between BCYE and GVPC agar for several isolates, demonstrating that morphology is also medium-dependent
- Distinct colony substructures, including concentric zonation, reticulate patterns and iridescent colours, were associated with predominantly filamentous growth
- Atypical colony morphologies of clinically relevant species on conventional growth media increase the risk of errors during first-tier identification of presumptive *Legionella* colonies
- The digital image repository generated in this study provides a resource for analyst and researcher training and encourages broader online sharing of *Legionella* colony morphology data, which may also support the development of machine-learning tools for rapid colony identification

## Acknowledgements

Funding was provided by the Swiss National Science Foundation (SNSF), Grant nr. 10004937

