## Supplementary information for "Diverse colony architectures and morphologies among *Legionella* species on conventional growth media"


#### Methods S1: Colony PCR

Colony morphology was observed for all after four and six days of incubation, and the outgrowth samples were tested with conventional Polymerase Chain Reaction (PCR) to refute the possibility of contamination or co-culture in the colonies. Briefly, outgrowth samples were screened by endpoint PCR using primer sets targeting *Legionella* spp., *L. pneumophila*, and *L. pneumophila* sg1 to confirm whether they corresponded to an *L. pneumophila* sg1 strain. Triplicate reactions per samples were run in 25 µL volumes (12.5 µL GoTaq G2 Green Master Mix (Prodega Corporation), 2.5 µL forward primer, 2.5 µL reverse primer, and 7.5 µL RNAse-free water), with colony material collected using a sterile pipette tip and added directly to the reaction mixture. A known *L. pneumophila* sg1 strain and RNAse-free water were used as positive and negative controls, respectively. PCR cycling consisted of 95˚C for 2 min, followed by 25 cycles of 95˚C for 30s, 55˚C for 30s, and 72˚C for 30s, with a final extension at 72˚C for 5 min. Finally, PCR amplicons were separated and visualized by electrophoresis on a 1% agarose gel.

### Outgrowth from atypical *L. pneumophila* colonies

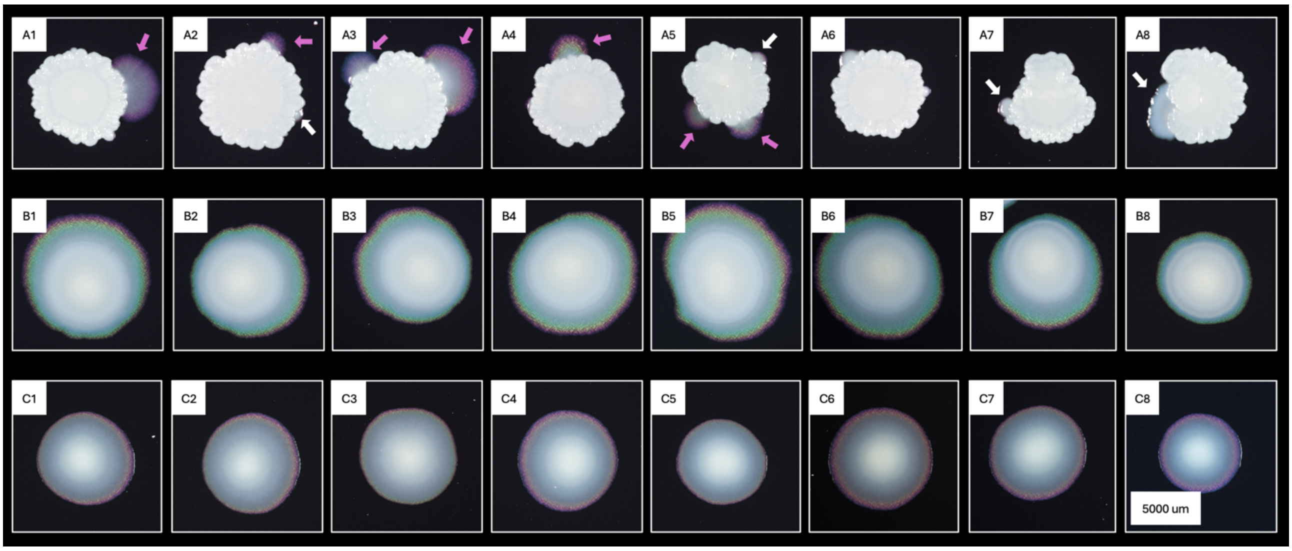


**FIGURE S1:** Papillate outgrowth in atypical *L. pneumophila* sg1(b) colonies revealing two morphological sub-types. (A) Eight replicates of original colonies where pink and white colonies show the papillate outgrowth (BCYE agar, 37 °C, 7 days). (B) Eight replicates of the iridescent outgrowth (pink arrows) (BCYE agar, 37 °C, 6 days). (C) Eight replicates of the white outgrowth (white arrows) (BCYE agar, 37 °C, 6 days). Duplicates of image S1A3, S1A8, S1B4 and S1C4 are shown in Figure 5A1, Figure 5A2, Figure 5B1 and Figure 5B2 respectively .

#### Filamentous growth and reticulate patterns

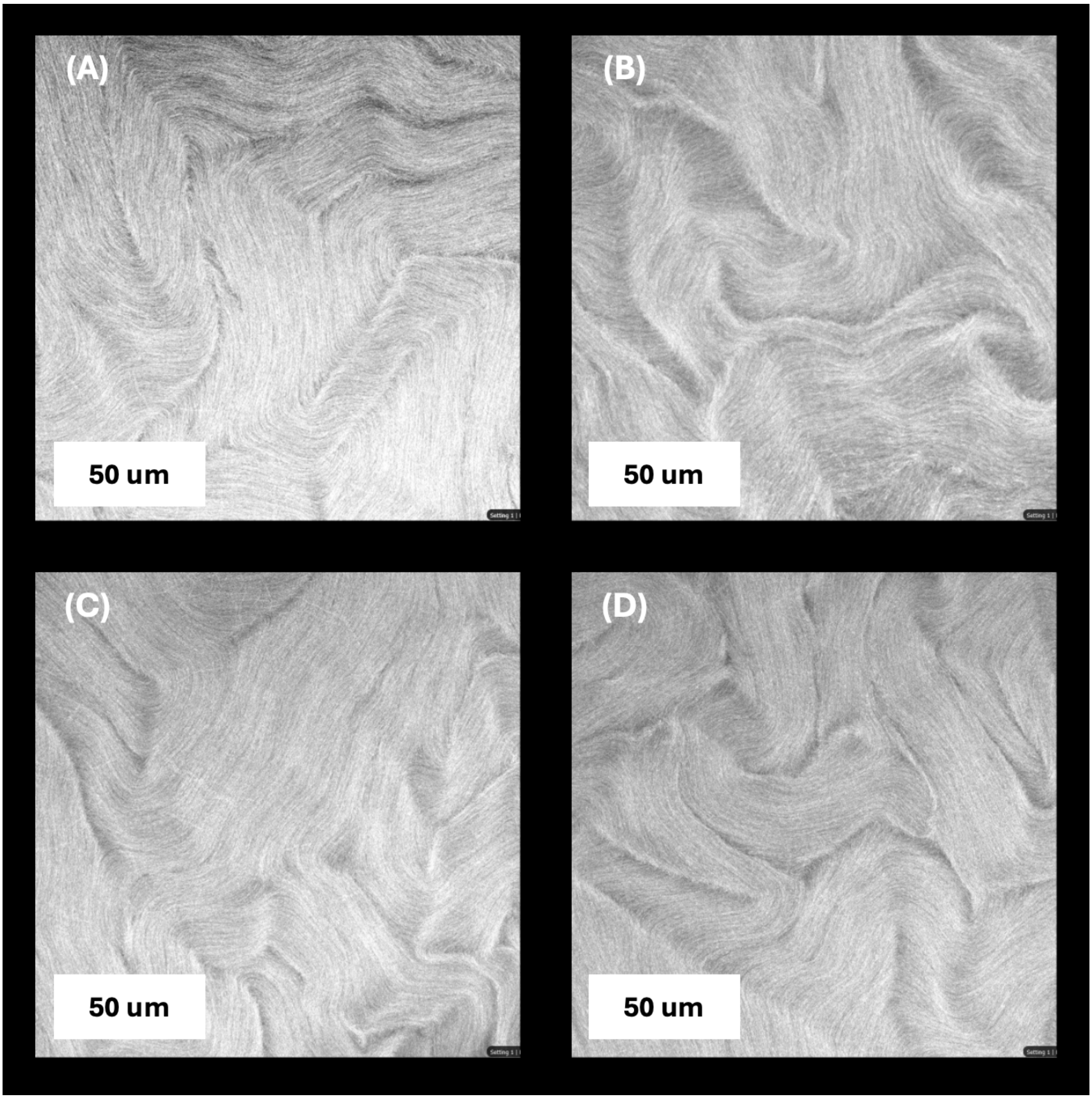


**FIGURE S2:** Reticulate patterns in *L. pneumophila* sg1 (BCYE agar, 37 °C, 6 days) caused by filamentous growth, imaged with confocal laser scanning microscopy. (A) Different orientation and slight offset of Figure 6C; (B-D) Additional image examples.

#### GVPC agar from two different suppliers

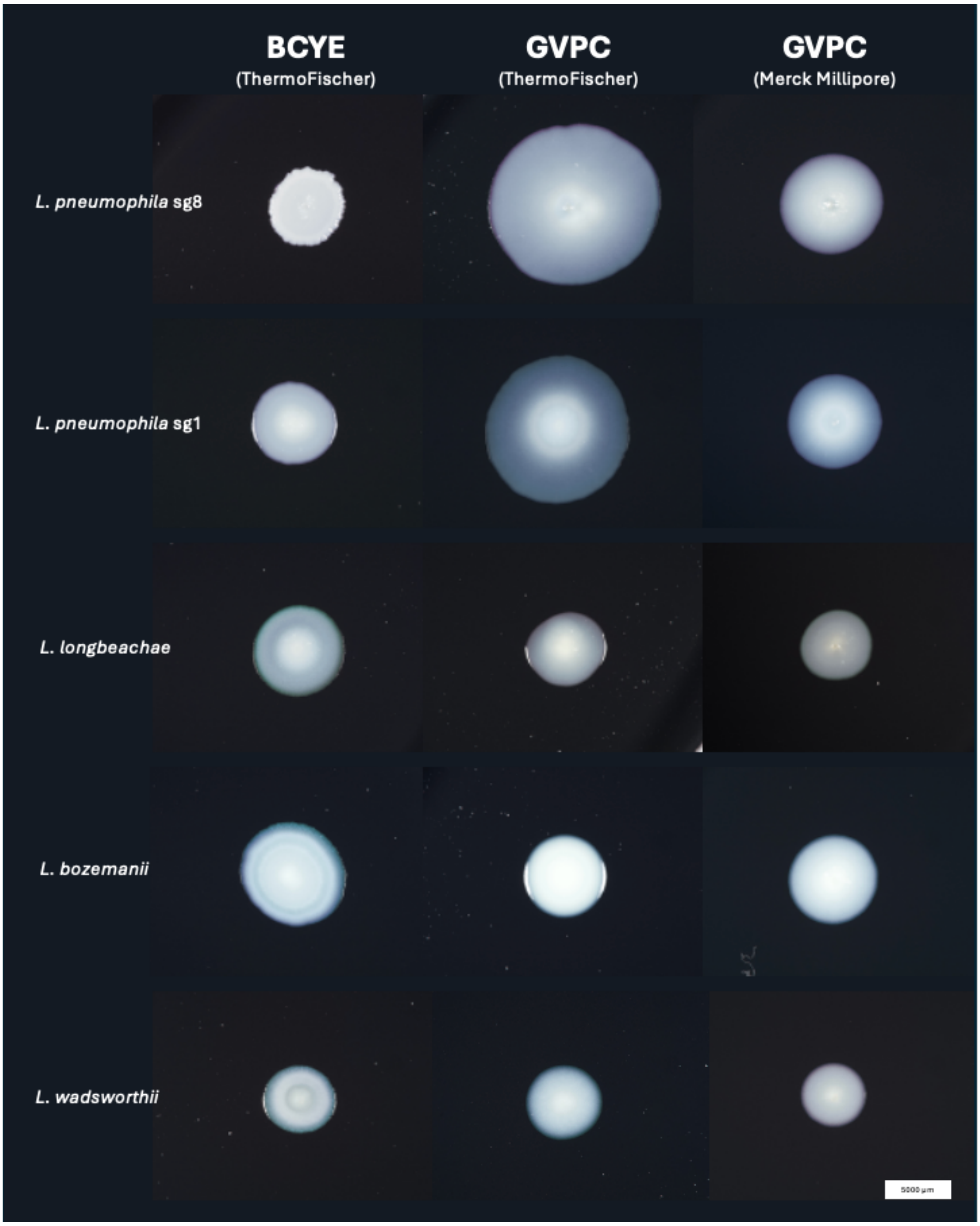


**FIGURE S3:** Comparison of five *Legionella* isolates on BCYE agar (ThermoFischer), GVPC agar (ThermoFischer) and GVPC agar (Merck Millipore), grown at 37 °C for six days. Notable differences are observed between different suppliers of GVPC agar, and the differences remain when the same supplier is used for GVPC and BCYE agar.

**TABLE S1:** Distinctive features of *Legionella* spp. colonies growing on conventional growth media (37 °C, 6 days). Descriptions are based on the images in Figure 2 of the manuscript, and the guidelines illustrated in Figure 1 and in the footnotes to the table.

| (Nr.) Species/serogroup | Media | Typical[1] | Size[2] | Margin | Colour[3] | Zonation[4] | Reticulate pattern[4] | Iridescence[4] |
|---|---|---|---|---|---|---|---|---|
| **(A)** *L. pneumophila* sg1 (a) | BCYE<br>GVPC | yes<br>somewhat* | large<br>very large | entire<br>slight lobate | white/blue-grey<br>white/blue-grey | multiple distinct bands with varying translucency<br>none; slight gradual outward translucency | moderate; narrow outer rim<br>ine; broad outer rim | pink/yellow<br>faint pink |
| **(B)** *L. pneumophila* sg1 (env) | BCYE<br>GVPC | yes<br>somewhat* | large<br>medium | entire<br>entire | white/blue-grey<br>white/blue-grey | multiple distinct bands with varying translucency<br>none; slight gradual outward translucency | prominent; broad outer rim<br>fine; broad outer rim | pink/orange<br>faint pink/blue |
| **(C)** *L. pneumophila* sg1 (b) | BCYE<br>GVPC | **no**<br>**no** | medium<br>medium | lobate<br>lobate | dense white/beige<br>dense white/beige | none<br>none | none<br>none | none<br>none |
| **(D)** *L. pneumophila* sg3 (env) | BCYE<br>GVPC | **no**<br>somewhat* | medium<br>large | lobate<br>slight lobate | dense white<br>white/blue-grey | faint translucent gap<br>none; slight gradual outward translucency | none<br>moderate; broad outer rim | none<br>pink/blue |
| **(E)** *L. pneumophila* sg4 (env-a) | BCYE<br>GVPC | yes<br>somewhat* | large<br>large | entire<br>slight lobate | white/blue-grey<br>white/pink | multiple faint bands with varying translucency<br>broad outer concentric band | fine; outer rim<br>prominent; broad outer rim | faint pink/blue<br>pink/orange |
| **(F)** *L. pneumophila* sg4 (env-b) | BCYE<br>GVPC | **no**<br>**no*** | medium<br>medium | slight lobate<br>slight lobate | dense white<br>blue/grey | lobate outer concentric band around centre<br>none; slight gradual outward translucency | fine; narrow outer rim<br>fine; narrow outer rim | faint blue<br>faint blue |
| **(G)** *L. pneumophila* sg5 (env) | BCYE<br>GVPC | **no**<br>somewhat | medium<br>small | lobate<br>entire | dense white<br>white/blue-grey | multiple distinct bands with concentric gaps<br>none; slight gradual outward translucency | fine; narrow outer rim<br>fine; narrow outer rim | faint pink/blue<br>faint pink |
| **(H)** *L. pneumophila* sg6 | BCYE<br>GVPC | yes<br>somewhat | large<br>very large | slight lobate<br>entire | white/blue-grey<br>white/blue-grey | none; gradual outward translucency<br>faint concentric bands of variable translucency | prominent; narrow outter rim<br>fine; narrow outer rim | blue/pink/yellow<br>faint blue |
| **(I)** *L. pneumophila* sg8 | BCYE<br>GVPC | **no**<br>yes | medium<br>medium | lobate<br>entire | dense white/beige<br>white/blue-grey | multiple distinct bands with varying translucency<br>none; slight gradual outward translucency | none<br>fine; broad outer rim | none<br>faint pink/blue |
| **(J)** *L. micdadei* | BCYE<br>GVPC | somewhat<br>somewhat* | medium<br>medium | entire<br>entire | white/blue-grey<br>white/blue-grey | multiple faint bands with varying translucency<br>none; slight gradual outward translucency | fine; broad outer rim<br>fine; narrow outer rim | blue<br>blue/pink |
| **(K)** *L. lonbeachae* | BCYE<br>GVPC | somewhat<br>somewhat* | medium<br>medium | entire<br>entire | white/blue-grey<br>white/blue-grey | multiple distinct bands and translucent rings<br>faint band around centre | prominent; broad outer rim<br>fine; narrow outer rim | blue/green<br>blue/green |
| **(L)** *L. bozemanii* | BCYE<br>GVPC | somewhat<br>yes | large<br>large | entire<br>entire | white/blue-grey<br>white/blue-grey | multiple distinct bands and translucent rings<br>none; slight gradual outward translucency | prominent; broad outer rim<br>fine; narrow outer rim | blue<br>blue/pink |
| **(M)** *L. maceachernii* | BCYE<br>GVPC | **no**<br>**no*** | small<br>small | entire<br>entire | dense white/beige<br>white/blue-grey | distinct opaque outer band and translucent ring<br>none; slight gradual outward translucency | fine; narrow outer rim<br>fine; narrow outer rim | faint blue/green<br>faint blue/green |

| | | | | | | | | |
|---|---|---|---|---|---|---|---|---|
| **(N)** *L. dumoffii* | BCYE<br>GVPC | **no**<br>**no*** | very large<br>medium | lobate<br>slight lobate | blue/grey<br>blue/grey | multiple, irregular translucent bands<br>faint tanslucent outer band | fine throughout<br>fine broad outer rim | faint blue/green<br>faint blue/green |
| **(O)** *L. erythra* | BCYE<br>GVPC | yes<br>yes | small<br>small | entire<br>entire | white/blue-grey<br>white/blue-grey | no; gradual outward translucency<br>faint bands of variable translucency | fine; narrow outer rim<br>fine; narrow outer rim | faint blue/pink<br>faint pink |
| **(P)** *L. wadsworthii* | BCYE<br>GVPC | **no**<br>yes | medium<br>medium | entire<br>entire | blue<br>blue/grey | multiple distinct bands and translucent rings<br>faint zones of variable translucency | prominent broad outer rim<br>fine; narrow outer rim | tropical blue<br>pink |
| **(Q)** *L. taurinensis* | BCYE<br>GVPC | somewhat<br>**no** | medium<br>medium | entire<br>entire | beige<br>translucent | faint zones, broad outer band<br>distinct zones off variable translucency | prominent broad outer rim<br>fine; broad outer rim | orange/yellow<br>yellow/beige |
| **(R)** *L. londiniensis* | BCYE<br>GVPC | yes<br>somewhat | medium<br>medum | entire<br>entire | white/blue<br>white/blue | no; slight gradual outward translucency<br>no; slight gradual outward translucency | fine; narrow outer rim<br>fine; narrow outer rim | pink/blue<br>pink/blue |
| **(S)** *L. feelei* | BCYE<br>GVPC | **no**<br>**no** | small<br>small | entire<br>entire | opaque white<br>opaque white | no; slight gradual outward translucency<br>no; slight gradual outward translucency | fine; narrow outer rim<br>fine; narrow outer rim | tropical blue<br>pink |
| **(T)** *L. anisa* | BCYE<br>GVPC | somewhat<br>somewhat | medium<br>small | entire<br>entire | opaque white<br>opaque white | multiple distinct bands and translucent rings<br>no; slight gradual outward translucency | prominent broad outer rim<br>very fine; narrow outer rim | blue<br>pink/blue |
| **(U)** *L. rubrilucens* | BCYE<br>GVPC | somewhat<br>somewhat | small<br>small | entire<br>entire | orange/beige<br>orange/beige | no; slight gradual outward translucency<br>no; slight gradual outward translucency | prominent; narrow outer rim<br>prominent; narrow outer rim | orange/red<br>orange/red |
| **(V)** *L. rubrilucens (env)* | BCYE<br>GVPC | somewhat<br>somewhat | small<br>small | entire<br>entire | yellow/beige<br>orange/beige | no; slight gradual outward translucency<br>no; slight gradual outward translucency | prominent; narrow outer rim<br>fine; narrow outer rim | orange/yellow<br>orange/red |
| **(W)** *L.gormanii* | BCYE<br>GVPC | **no**<br>yes | medium<br>large | entire<br>entire | opaque white<br>white/blue | multiple distinct bands<br>no; slight gradual outward translucency | none<br>fine; narrow outer rim | none<br>pink/blue |
| **(X)** *L. jordanis* | BCYE<br>GVPC | yes<br>yes* | medium<br>medium | entire<br>entire | white/beige<br>white/blue | faint zones of variable translucency<br>no; slight gradual outward translucency | fine; narrow outer rim<br>fine; narrow outer rim | pink<br>blue |

[1] Based on general description (see introduction); “somewhat” implies moderate diversion from general description; * means distinct differences between GVPC and BCYE colonies

[2] Size as colony surface area. Small < 20 $mm^2$, medium: 20 – 40 $mm^2$; large: 40 – 50 $mm^2$; very large: >50 $mm^2$

[3] Describes overall colour, not including iridescence; “blue-grey” suggest translucent white on the black agar background

[4] See Figure 1
